# Consistent Mesenteric Lymph Incretin Output Across Three Common Wild-Type Mouse Strains: Reference Values for GIP and GLP-1 Secretion

**DOI:** 10.64898/2026.12.04.771209

**Authors:** Rachel C Wills, Jack Drda, Peter Goslin, Patrick Tso, Alison B. Kohan

## Abstract

The incretin hormones glucose-dependent insulinotropic polypeptide (GIP) and glucagon-like peptide-1 (GLP-1) are released from enteroendocrine K- and L-cells in response to nutrient ingestion, functioning as central regulators of postprandial metabolism. While the majority of incretin hormones are transported systemically via the bloodstream, a significant and highly concentrated amount is secreted directly into the intestinal lymph. Circulating incretin concentrations have been extensively studied in the blood, yet far less is known about their concentrations and secretion kinetics within the intestinal lymphatic compartment, where hormones are secreted directly from the gut prior to dilution, degradation, and hepatic extraction. Using the mesenteric lymph cannulation model, we quantified lymphatic GIP and GLP-1 secretion following nutrient stimulation in three commonly used wild-type mouse strains (C57BL/6J, 129X1/SvJ, and FVB/N). These data establish baseline reference values for lymphatic incretin secretion in commonly used strains and may support specific strain selection in studies of incretin biology and metabolic physiology.

## Introduction

The incretin hormones, glucose-dependent insulinotropic polypeptide (GIP) and glucagon-like peptide-1 (GLP-1), are critical regulators of postprandial metabolic homeostasis [1,2]. These peptides are synthesized and secreted from specialized enteroendocrine cells within the intestinal epithelium. GIP is primarily released from K-cells in the proximal small intestine in response to mixed nutrient ingestion, where it signals adipocyte to uptake lipids and enhances insulin secretion, promoting triglyceride and glucose clearance from the blood [2–6]. In contrast, GLP-1 is produced by L-cells in the distal ileum and colon, acting to suppress appetite and inhibit gastrointestinal motility [2,5–7]. Both peptides are released after the appearance of luminal nutrients and are responsible for enhancing glucose-stimulated insulin secretion from pancreatic ß-cells [2,7–9]. Beyond these signaling roles, endogenous GLP-1 is particularly vital for regulating lipid metabolism, as receptor blockade of GLP-1R leads to significant increases in intestinal lymphatic triglyceride output [6,10]. While pharmacological agonists like semaglutide and tirzepatide have reshaped the treatment of obesity and diabetes, their effects are often a result of systemic stability rather than the rapid, localized dynamics of endogenous peptides [11–13].

The journey of these hormones from the gut to systemic circulation is governed by a distinct anatomical bifurcation, involving either the portal vein or the mesenteric lymphatics. While water-soluble molecules such as amino acids and carbohydrates typically enter the portal vein to reach the liver, dietary fats are packaged as nascent chylomicrons that traverse the lymphatic system [14–18]. Incretins are secreted basolaterally in tandem with these lipids, making the mesenteric lymph a direct, undiluted reservoir for gastrointestinal hormones [19–24]. This distinction is critical because once these hormones encounter the vascular endothelium or systemic circulation, they face the immediate hurdle of enzymatic degradation by dipeptidyl peptidase-4 (DPP-4) [19–23].

This enzymatic environment makes systemic plasma a poor medium for observing true secretory rates. Both hormones are subject to rapid inactivation. In pigs, nearly half of GLP-1 is degraded before leaving the gut bed, with a plasma half-life of just 1.5 minutes. GIP is only marginally more stable at approximately 4 minutes. Studies in rat models have identified intestinal lymph as a far more sensitive transport route, showing that lymphatic incretin concentrations reach much higher levels than those in the blood, particularly following high-fat meals [25–28]. Consequently, systemic measurements often reflect rapid clearance and dilution rather than the actual physiological output of the enteroendocrine cells [19–23,28].

To overcome these physiological barriers and precisely quantify secretion, we utilized a mesenteric lymph cannulation model in mice [29,30]. This surgical approach allows for the time-resolved measurement of intestinal products before they are subjected to hepatic extraction or renal clearance [26,31]. Because C57BL/6J, 129X1/SvJ, and FVB/N mice serve as the foundational backgrounds for most metabolic research but differ significantly in nutrient handling, we used this model to define baseline lymphatic incretin secretion across these strains [32–35]. By comparing hormone output directly to lymphatic glucose and triglyceride transport, we sought to determine whether strain-dependent differences in metabolism stem from generalized nutrient absorption or the selective regulation of gut hormone secretion.

## Materials and Methods

### Animals

Male C57BL/6J, 129X1/SvJ, and FVB/N mice obtained from Jackson Labs. All animals were age-matched and maintained under standard housing conditions with ad libitum access to chow and water. All procedures were approved by the Institutional Animal Care and Use Committee and comply with the NIH Guide for the Care and Use of Laboratory Animals.

### Mesenteric Lymph Cannulation

Mice underwent mesenteric lymph duct cannulation and duodenal infusion tube placement under isoflurane anesthesia, as previously described in the lymph fistula mouse model [29,30]. Mice were placed under isoflurane anesthesia (start at 5% and 2% maintenance during surgery), while both mesenteric lymph duct cannula and duodenal infusion tubes were placed [29,30]. Mice were placed on a heated surgical pad prior to surgery. A surgical incision was made along the midline and the abdominal viscera and the mesenteric lymph duct exposed. The duct is partially cut at the proximal end, and the catheter tip (Braintree Scientific, #MRE-025) was inserted at the outermost part of the duct. After lymph was visualized, the catheter was fastened with a drop of surgical adhesive. After mesenteric lymph cannulation, the stomach was exposed and drawn partially out of the abdominal cavity. An 18-gauge needle was used to insert the Micro-Renathane® tubing (Braintree Scientific, #MRE-037) into the stomach just past the pyloric sphincter into the duodenum. This tubing was then secured with a purse-string suture. Using 5-0 sutures, the incision was closed, and mice were placed in Snuggle restraint jacket (Lomir Inc, #MS02.5PM). Restrained mice were placed on a rotator table in a temperature and humidity-controlled polyacrylic container (12” W × 14” L × 8” H) with a vented filter-top. The externalized duodenal feeding tube was connected to a Harvard infusion pump.

Mice were then immediately given a 300 μl mixed meal bolus of Ensure [Fresenius Kabi, #830307310]), followed by continuous glucose/saline at 0.3 ml/h. After the initial lipid bolus, mice continuously received 5% glucose: saline, at a 0.3 ml/h infusion rate, via duodenal tube to compensate for fluid and electrolyte loss due to lymphatic drainage, except during lipid bolus delivery.

The externalized lymph catheter was carefully placed to allow gravity flow of lymph into 1.5 ml Eppendorf collection tubes on ice. Lymph was collected on ice just prior to lipid infusion, every 15 minutes for the first hour, and then hourly for an additional 2 h, totaling a 3 h study period. The collected lymph samples were weighed for flow-rate determination and were subsequently tested for triglyceride and glucose concentrations using colorimetric assays and GIP and GPL-1 by enzyme-linked immunosorbent assays (ELISA).

### Hormone and Metabolite Measurements

GIP and GLP-1 concentrations in lymph were measured by ELISA. GIP levels were measured using the Rat/Mouse GIP ELISA Kit (Millipore, St Charles, MO). This GIP ELISA measures both active (1-42) and inactive GIP (3-42) levels. GLP-1 levels were measured by the Multi Species GLP-1 ELISA kit (Millipore, St Charles, MO). The GLP-1 ELISA kit measures biologically active GLP-1 (7-36 amide and 7-37 amide), with no cross reactivity reported with GLP-2, inactive GLP-1 (9-37), inactive GPL-1 (9-37 amide), or glucagon.

Glucose concentrations in lymph were measured using a commercially available Glucose Oxidation kit (Genzyme Diagnostics, Charlottetown, PEI, Canada). Triglyceride concentrations were measured using a commercially available kit (Randox Laboratories, Crumlin, Northern Ireland, UK).

Total hourly output for GIP, GLP-1, glucose, and triglyceride was calculated as concentration × lymph flow rate. Total output over the experimental period was calculated as the sum of all outputs.

### Statistical Analysis

Data are presented as mean ± SEM. Comparisons among strains were performed using ANOVA with post hoc testing. Statistical significance was defined as P < 0.05.

## Results

### Total Lymphatic Output

The first output we tested for variability between strains was overall lymphatic output. In all strains, in response to the mixed meal, Ensure, there was a rapid increase in lymph output during the 15 min and 30 min time points, with the highest rate at 30 mins (Figure 1A). There was a rapid increase in lymph flow rate across all three mouse strains within 15-45 minutes of collection. Lymph flow rates peaked by 1 hour for all three strains and remained consistent for each strain after this peak (from1-3 hours).

**Figure 1.**
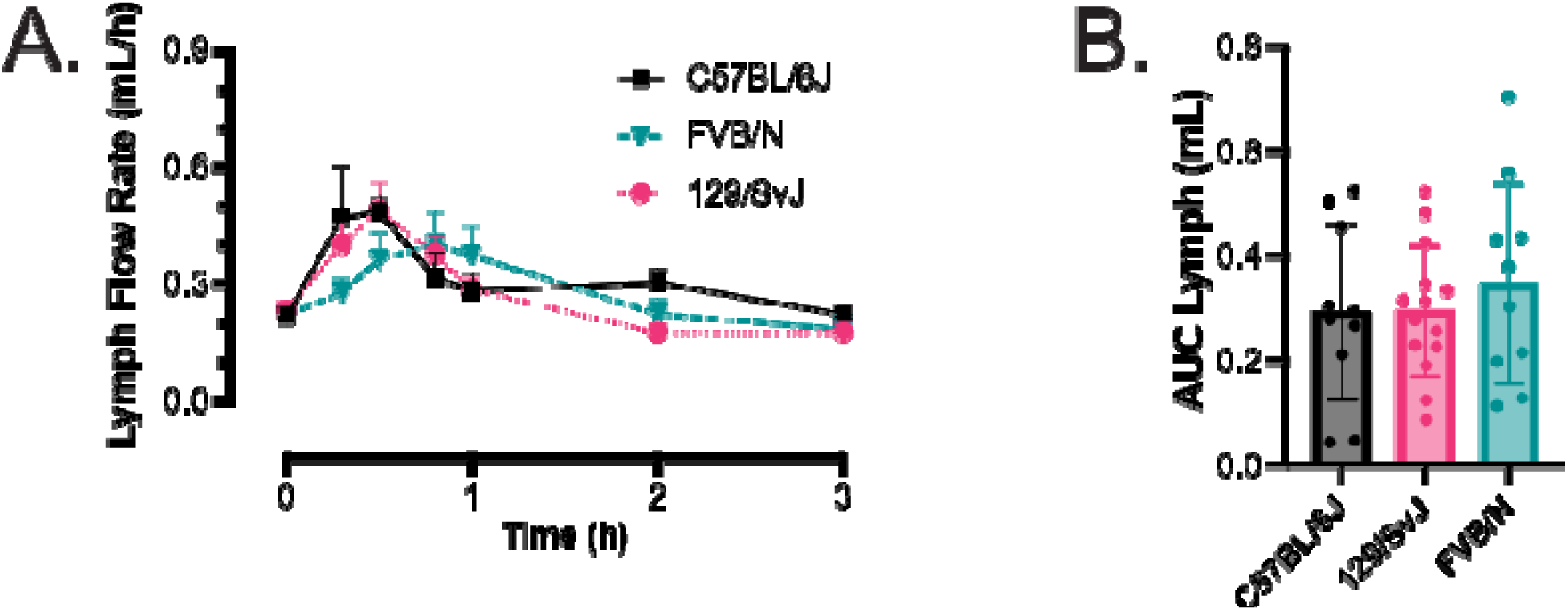
Strain-dependent differences in total lymphatic flow rate. (A) Hourly lymph flow rate (mL/h). (B) Total lymphatic output over 3 hours (mL/h), taken from area under the curve (AUC) of individual time course traces. Data are all presented as mean ± SEM.

Specific analysis of the first hour of flow rate between the three mouse strains showed us that C57BL/6J and 129X1/SvJ mice had a similar flow rate for the first hour that peaked in flow volume at 30 min (0.488±0.034 and 0.493±0.068 mL/h, respectively), while FVB/N mice were slightly slower to peak in their lymph flow volume, at 45 min (0.405±0.081 mL/h) (Figure 1A). Area under the curve (AUC) analysis was also performed for the individual traces (Figure 1B) and the total volume of lymphatic output (mL) over the duration of the experiment was the similar for all three strains of mice. This indicates that despite some strain differences during initial lymph flow, lymph flow rate remains comparable among strains after the first hour of collection. Lastly, total lymph flow remained similar among strains. Given the uniformity in lymphatic flow, we next examined whether incretin hormonal composition of the lymph similarly varied across strains.

### Strain-Dependent Differences in Total Lymphatic GIP Output

Lymphatic GIP output was comparable across all three strains, despite the initial strain variability in lymph flow rate. Baseline values between C57BL/6J (21.923**±**2.854 pg/h), 129X1/SvJ6J (26.284**±**5.200 pg/h), and FVB/N6J (29.183**±**4.582 pg/h) were consistent, indicating no immediate strain specific differences in pre-prandial lymphatic GIP levels (Figure 2A). In response to the mixed meal bolus (Ensure), GIP output rapidly increased over the first hour of the experiment and gradually returned to baseline through the remainder of the experiment. All three species had similar GIP output and showed a peak in lymphatic GIP output at 30 min: C57BL/6J (557.270 **±**96.364pg/h), 129X1/SvJ6J (453.599**±**84.563 pg/h), and FVB/N6J (414.564**±**84.899 pg/h) (Figure 2A). The overall lymphatic output of GIP was also not different between the three strains, as shown by AUC analysis for the duration of the experiment (Figure 2B).

**Figure 2.**
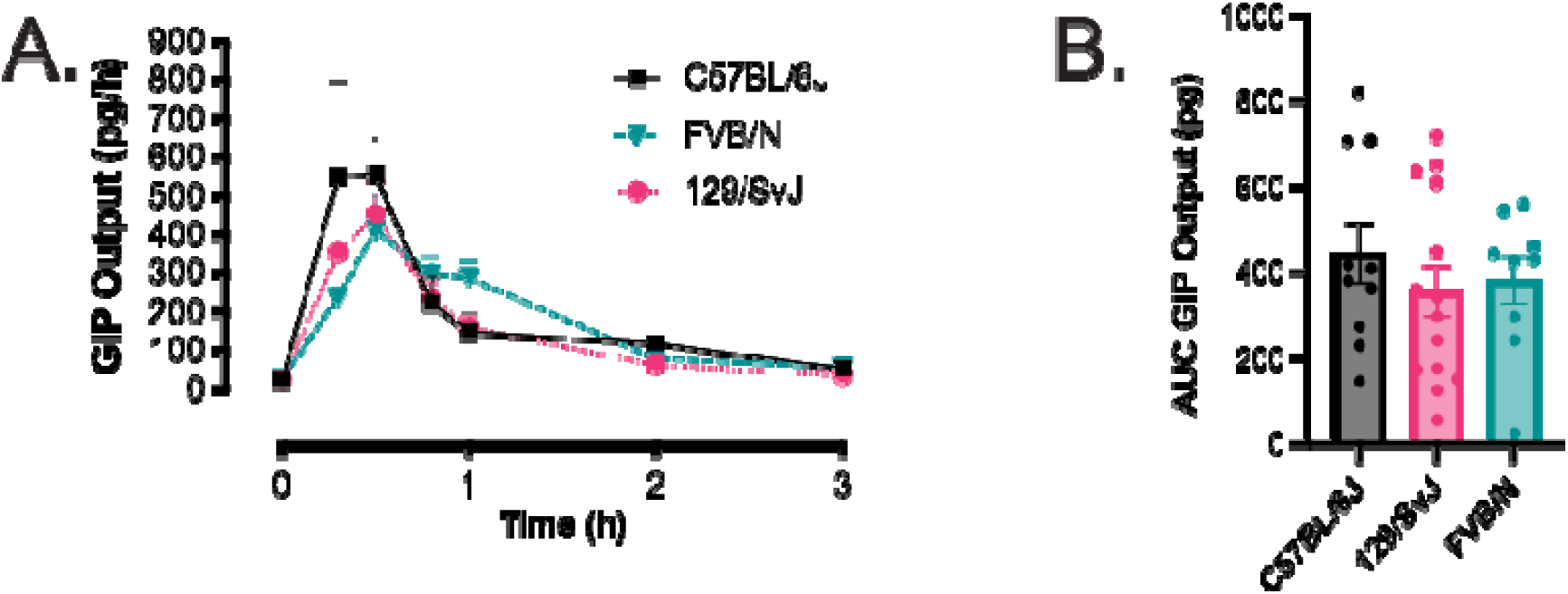
Strain-dependent differences in total lymphatic GIP secretion. (A) GIP secretion (pg/h). (B) Total GIP output over the 3-hour time course (pg), taken from area under the curve (AUC) of individual time course traces. Data are all presented as mean ± SEM.

Overall, there were no differences in GIP output, indicating no strain-dependent variation in enteroendocrine GIP secretion.

### Strain-Dependent Differences in GLP-1 Secretion

Similar to GIP, total lymphatic GLP-1 output was consistent between the three stains over the duration of the experiment (Figure 3A). The baseline values of GLP-1 secretion into lymph were similar from strain to strain: C57BL/6J (0.002**±**0.0003 pmol/h), 129X1/SvJ6J (0.011**±**0.003 pmol/h), and FVB/N6J (0.006**±**0.002 pmol/h) (Figure 3A). After being given the mixed meal bolus, lymphatic output of GLP-1 quickly rose within the first hour and then returned near baseline by the end of the experimental time (Figure 3A). Though the values were not significantly different, there were some slight differences in the timing of peak GLP-1 lymphatic output (Figure 3A). C57BL/6J mice had GLP-1 peak output at 15 min (0.075**±**0.0357 pmol/h), followed by a rapid clearance. The 129X1/SvJ mice had peak output at 30 min (0.055**±**0.010 pmol/h), also followed by a rapid clearance of lymphatic output. Finally, FVB/N showed a peak in GLP-1 output at 45 min (0.046**±**0.010 pmol/h) followed by a more gradual decrease in lymphatic output over the remaining time, though still nearing baseline. Overall, the AUC analysis showed no differences in the overall lymphatic output of GLP-1 during the experiment time course (Figure 3B).

**Figure 3.**
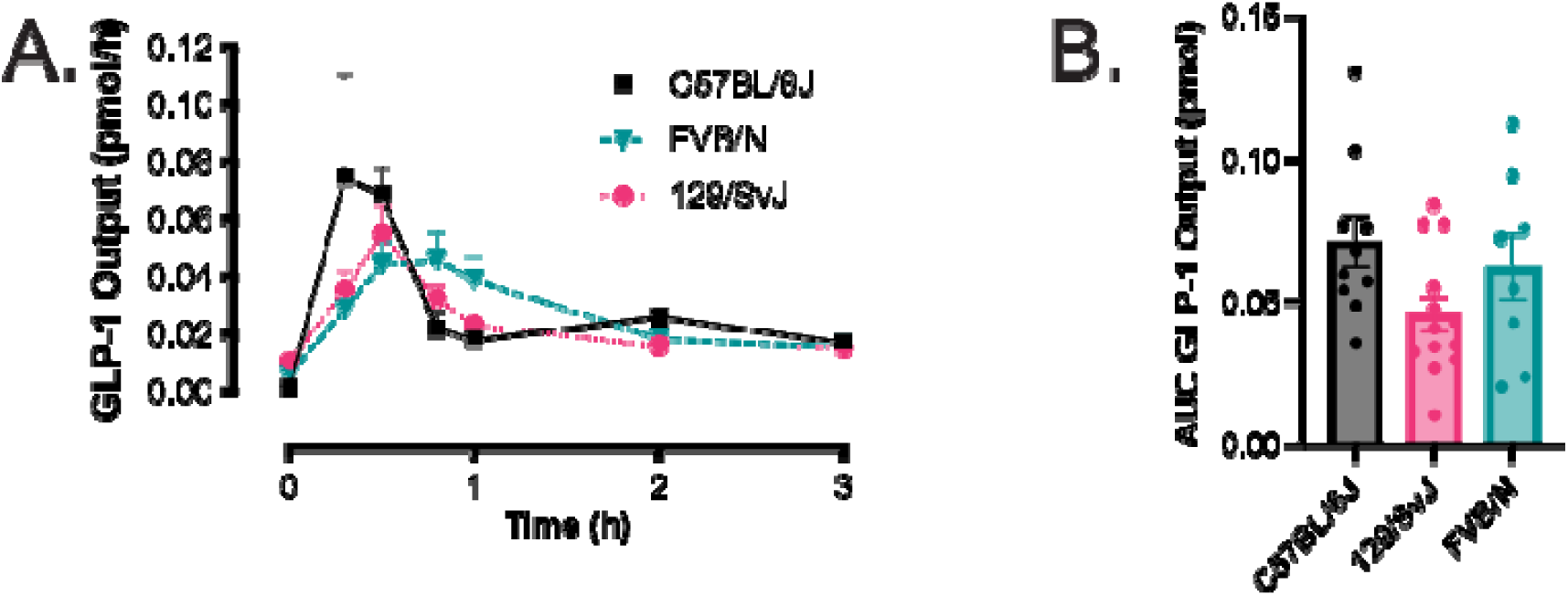
Strain-dependent differences in total lymphatic GLP-1 secretion. (A) Hourly GLP-1 secretion rate (pmol/h). (B) Total GLP-1 output over 3 hours (pmol), taken from area under the curve (AUC) of individual time course traces. Data are all presented as mean ± SEM.

The lack of difference in lymphatic GLP-1 output again indicated there are no major strain-dependent variations in strain specific secretion.

The consistency in both GIP and GLP-1 secretion across strains prompted us to examine whether this hormonal uniformity was reflected in the downstream metabolic responses. We therefore measured lymphatic concentrations of glucose and triglycerides, key metabolites known to be regulated by these incretin hormones, to determine whether the biochemical composition of the lymph varied similarly across strains.

### Lymphatic Glucose and Triglyceride Output is Comparable Across Strains

As expected, baseline values did not differ between strains for lymphatic glucose output: C57BL/6J (0.222**±**0.040 mg/h), 129X1/SvJ6J (0.093**±**0.038 mg/h), and FVB/N6J (0.162**±**0.070 mg/h) (Figure 4A). However, there were some differences between strains time of peak lymphatic glucose output. C57BL/6J mice showed an initial increase in glucose output at 15 min, which declined and then peaked at 2 h (1.376**±**0.362 mg/h) (Figure 4A). 129X1/SvJ mice showed elevation at 30 min and then plateau in glucose output until the peak of lymphatic glucose output at 2 h, as well (0.943**±**0.382 mg/h) (Figure 4A). FVB/N mice did show a difference in their glucose output timing, peaking at 45 min (1.521**±**0.239 mg/h), followed by a gradual decrease in output for the rest of the experimental time. Despite some kinetic differences, AUC analysis also showed that there were no significant differences in overall glucose output over the course of the experiment (Figure 4B).

**Figure 4.**
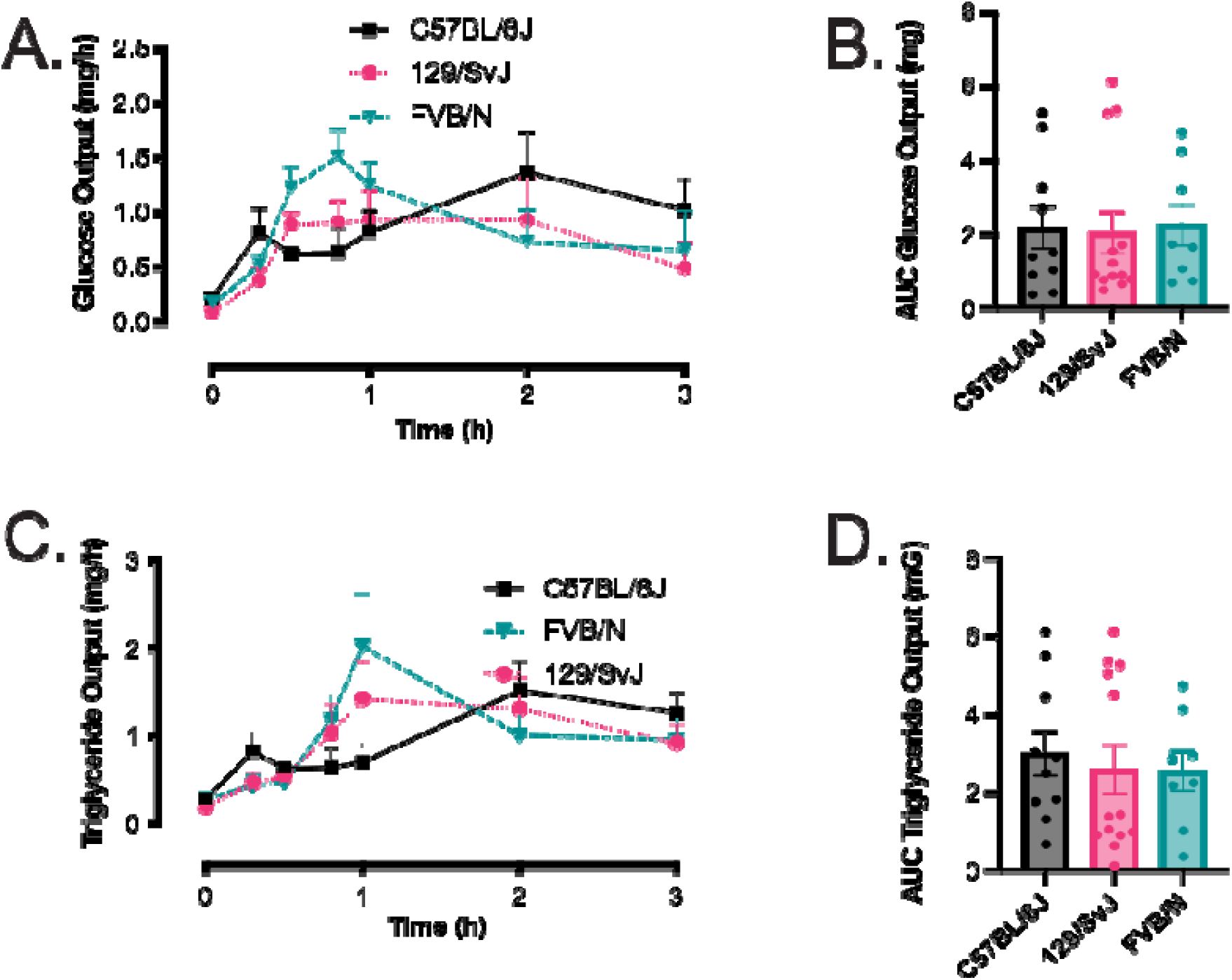
Lymphatic glucose and triglyceride transport across strains. (A) Hourly glucose transport (mg/h). (B) Total glucose output over the 3-hour time course (mg), taken from area under the curve (AUC) of individual time course traces. Data are all presented as mean ± SEM. (C) Hourly lymph flow rate (mg/h). (D) Total lymphatic output over 3 hours (mg), taken from area under the curve (AUC) of individual time course traces. Data are all presented as mean ± SEM.

Similarly, baseline values for lymphatic triglyceride output were similar among strains: C57BL/6J (0.272**±**0.039 mg/h), 129X1/SvJ6J (0.193**±**0.043 mg/h), and FVB/N6J (0.279**±**0.052 mg/h) (Figure 4C). There were some observed trends in peak output timing between the three strains. Similar to glucose output, C57BL/6J mice showed an initial spike in triglyceride output at 15 min, but the overall peak in output of triglyceride occurred at 2 h (1.524**±**0.320 mg/h), which tracks with previously reported fat absorption and postprandial release of lipids into lymph. 129X1/SvJ mice show an absolute peak in triglyceride output at 1 h (1.428**±**0.424 mg/h), but output remained elevated through the next 2 h of the experiment (Figure 4C). The FVB/N mice also showed peak triglyceride output at 1 h (2.032**±**0.599 mg/h), and this decreased slightly over the next 2 h of the experiment (Figure 4C). AUC analysis showed that the overall output of lymph triglyceride concentrations did not show any significant differences between strains (Figure 4D), suggesting that triglyceride absorption was also not different between mouse strains.

Taken together, these findings suggest that strain-dependent similarities in nutrient absorption may play a role in timing of incretin output, but these differences are minor in overall quantification.

## Discussion

The incretin hormones GIP and GLP-1 are at the forefront of a therapeutic revolution, with GLP-1 receptor agonists and dual GIP/GLP-1 agonists fundamentally reshaping the treatment of type 2 diabetes, obesity, and cardiometabolic disease. As pharmacological interest in these hormones accelerates, so too does the demand for reproducible, physiologically accurate measurement of their secretion. Yet a critical gap has persisted: the lack of reference values for incretin secretion within the intestinal lymph, a compartment that captures these hormones closer to the source of secretion and before the degradation and that accompanies portal transit. This study addresses that gap directly, establishing baseline lymphatic GIP and GLP-1 secretion across three of the most widely used wild-type mouse strains and demonstrating that incretin secretion and function is consistent across genetic backgrounds. These findings have implications for the reproducibility and interpretability of incretin research.

The consistency of GIP and GLP-1 secretion across C57BL/6J, 129X1/SvJ, and FVB/N mice is a significant finding for the field. Many transgenic and knockout models central to incretin and metabolic research are generated on C57BL/6J or mixed 129X1 backgrounds [35–37], raising the question of whether genetic background itself confounds enteroendocrine phenotypes. Our data suggest that baseline enteroendocrine function is conserved across these strains, supporting the validity of cross-strain comparisons and reducing concern that strain selection introduces systematic bias into measures of incretin secretion. We demonstrate that GIP and GLP-1 secretion into mesenteric lymph does not differ between C57BL/6J, 129X1/SvJ, and FVB/N mice, neither does glucose or triglyceride absorption or lymphatic secretion.

The lymph fistula model uniquely permits measurement of hormone secretion prior to systemic degradation [25–27,30,38] . Plasma measurements underestimate true intestinal secretion due to rapid DPP-IV-mediated cleavage and hepatic extraction, obscuring the actual output of enteroendocrine K- and L-cells [24,39] . However, by sampling directly from mesenteric lymph, hormone output at the level of intestinal secretion can be captured, providing a more accurate reflection of enteroendocrine activity. However, it has been previously reported that DPP-IV is found in mesenteric lymph [24,27,40]. A major limitation to this study is the lack of measuring strain specific differences in DPP-IV lymphatic output and specific activity. It would be possible in future studies to measure both incretin and DPP-IV levels, with and without enzymatic inhibition of DPP-IV activity. Furthermore, we did not sample both plasma and lymph levels of incretins, so any strain specific differences in the appearance in plasma is a weakness of the present study. However, it would be interesting future direction to determine how much of lymphatic incretins contributes to the total plasma pool. Measuring the differences in plasma appearance of GIP and GLP-1 with and without lymph diversion by the cannulation model would further address this gap.

We have shown that these backgrounds may play less role in inherent differences in enteroendocrine function and may not influence metabolic phenotypes. Whether there are still strain differences in K- and L-cell density, nutrient sensing pathways, neural signaling, or paracrine interactions warrants further investigation. It is known that glucose and long-chain fatty acid (LCFA) absorption stimulates the secretion of both GIP and GLP-1. However, the consumption of medium-chain fatty acids (MCFA) has only been utilized to study some incretin secretion dynamics [41]. Due to the differences in absorptive routes for LCFAs and MCFAs, it would be beneficial to understand if nutrient changes impacted incretin secretion differently between the three mouse strains.

Taken together, these data establish reference values for lymphatic GIP and GLP-1 secretion in commonly used wild-type mouse strains and demonstrate that incretin secretion into the intestinal lymph is reproducible across genetic backgrounds. At a moment when incretin-based therapies are redefining metabolic medicine, this data may be used to support the accurate and reproducible quantification of lymphatic incretin secretion, enabling more confident interpretation of incretin biology across the experimental models that drive this rapidly evolving field.

## Notes

### Competing Interest Statement

The authors have declared no competing interest.

### Funding

- NIH Common Fund: 1R01DK143623-01

## References

[1] J.M.E. Knapper, A. Heath, J.M. Fletcher, L.M. Morgan, V. Marks, GIP and GLP-1(7–36)amide secretion in response to intraduodenal infusions of nutrients in pigs, Comp. Biochem. Physiol. Part C: Pharmacol., Toxicol. Endocrinol. 111 (1995) 445–450. 10.1016/0742-8413(95)00046-1.

[2] L.M. Morgan, The role of the entero-insular axis in insulin secretion, Biochemical Society Transactions 18 (1990) 101–102. 10.1042/bst0180101.

[3] S.R. Bloom, J.M. Polak, Gut hormones, Proc. Nutr. Soc. 37 (1978) 259–271. 10.1079/pns19780037.

[4] K.B. Lauritsen, A.J. Moody, K.C. Christensen, S.L. Jensen, Gastric Inhibitory Polypeptide (GIP) and Insulin Release after Small-Bowel Resection in Man, Scandinavian Journal of Gastroenterology 15 (1980) 833–840. 10.3109/00365528009181538.

[5] A. Psichas, L.L. Glass, S.J. Sharp, F. Reimann, F.M. Gribble, Galanin inhibits GLP-1 and GIP secretion via the GAL1 receptor in enteroendocrine L and K cells, Br. J. Pharmacol. 173 (2016) 888–898. 10.1111/bph.13407.

[6] I.R. Tough, M.L. Lund, B.A. Patel, T.W. Schwartz, H.M. Cox, Paracrine relationship between incretin hormones and endogenous 5-hydroxytryptamine in the small and large intestine, Neurogastroenterol. Motil. 35 (2023) e14589. 10.1111/nmo.14589.

[7] S. Mojsov, G.C. Weir, J.F. Habener, Insulinotropin: glucagon-like peptide I (7-37) co-encoded in the glucagon gene is a potent stimulator of insulin release in the perfused rat pancreas., J. Clin. Investig. 79 (1987) 616–619. 10.1172/jci112855.

[8] K. Miyawaki, Y. Yamada, H. Yano, H. Niwa, N. Ban, Y. Ihara, A. Kubota, S. Fujimoto, M. Kajikawa, A. Kuroe, K. Tsuda, H. Hashimoto, T. Yamashita, T. Jomori, F. Tashiro, J. Miyazaki, Y. Seino, Glucose intolerance caused by a defect in the entero-insular axis: A study in gastric inhibitory polypeptide receptor knockout mice, Proc. Natl. Acad. Sci. 96 (1999) 14843–14847. 10.1073/pnas.96.26.14843.

[9] J.J. Holst, C. Ørskov, O.V. Nielsen, T.W. Schwartz, Truncated glucagon-like peptide I, an insulin-releasing hormone from the distal gut, FEBS Lett. 211 (1987) 169–174. 10.1016/0014-5793(87)81430-8.

[10] M.F. Tansy, F.M. Kendall, Gastrointestinal Hormones and the Quantitation of Spontaneous Duodenal Motor Activity, Toxicol. Pathol. 16 (1988) 118–122. 10.1177/019262338801600203.

[11] W.T. Garvey, J.I. Mechanick, E.M. Brett, A.J. Garber, D.L. Hurley, A.M. Jastreboff, K. Nadolsky, R. Pessah-Pollack, R. Plodkowski, R. of the A.O.C.P. Guidelines, American Association of Clinical Endocrinologists and American College of Endocrinology Comprehensive Clinical Practice Guidelines Formedical Care of Patients with Obesity, Endocr. Pr. 22 (2016) 1–203. 10.4158/ep161365.gl.

[12] N.A. ElSayed, G. Aleppo, V.R. Aroda, R.R. Bannuru, F.M. Brown, D. Bruemmer, B.S. Collins, M.E. Hilliard, D. Isaacs, E.L. Johnson, S. Kahan, K. Khunti, J. Leon, S.K. Lyons, M.L. Perry, P. Prahalad, R.E. Pratley, J.J. Seley, R.C. Stanton, R.A. Gabbay, A.D. Association, Obesity and Weight Management for the Prevention and Treatment of Type 2 Diabetes: Standards of Care in Diabetes—2023, Diabetes Care 46 (2022) S128–S139. 10.2337/dc23-s008.

[13] V. Perkovic, K.R. Tuttle, P. Rossing, K.W. Mahaffey, J.F.E. Mann, G. Bakris, F.M.M. Baeres, T. Idorn, H. Bosch-Traberg, N.L. Lausvig, R. Pratley, F.T.C. and Investigators, Effects of Semaglutide on Chronic Kidney Disease in Patients with Type 2 Diabetes, N. Engl. J. Med. 391 (2024) 109–121. 10.1056/nejmoa2403347.

[14] E. Guillot, P. Vaugelade, P. Lemarchali, A.R. Rat, Intestinal absorption and liver uptake of medium-chain fatty acids in non-anaesthetized pigs, Br. J. Nutr. 69 (1993) 431–442. 10.1079/bjn19930045.

[15] A. Bernard, H. Carlier, Absorption and intestinal catabolism of fatty acids in the rat: effect of chain length and unsaturation, Exp. Physiol. 76 (1991) 445–455. 10.1113/expphysiol.1991.sp003511.

[16] I.I.M. Cm, R.F. Dowell, D. Pritchett, Portal transport of absorbed lipids in rats, Am. J. Physiol.-Gastrointest. Liver Physiol. 261 (1991) G530–G538. 10.1152/ajpgi.1991.261.3.g530.

[17] A. Bernard, C. Caselli, H. Carlier, Linoleic Acid Chyloportal Partition and Metabolism during Its Intestinal Absorption, Ann. Nutr. Metab. 35 (1991) 98–110. 10.1159/000177632.

[18] B.A. Fielding, J.S. Samra, C.L. Ravell, K.N. Frayn, Metabolism of individual fatty acids during infusion of a triacylglycerol emulsion, Lipids 34 (1999) 535–541. 10.1007/s11745-999-0395-3.

[19] C.F. Deacon, L. Pridal, L. Klarskov, M. Olesen, J.J. Holst, Glucagon-like peptide 1 undergoes differential tissue-specific metabolism in the anesthetized pig, Am. J. Physiol.- Endocrinol. Metab. 271 (1996) E458–E464. 10.1152/ajpendo.1996.271.3.e458.

[20] C.F. Deacon, M.A. Nauck, J. Meier, K. Hu cking, J.J. Holst, Degradation of Endogenous and Exogenous Gastric Inhibitory Polypeptide in Healthy and in Type 2 Diabetic Subjects as Revealed Using a New Assay for the Intact Peptide1, J. Clin. Endocrinol. Metab. 85 (2000) 3575–3581. 10.1210/jcem.85.10.6855.

[21] T. Vilsbøll, H. Agersø, T. Krarup, J.J. Holst, Similar Elimination Rates of Glucagon- Like Peptide-1 in Obese Type 2 Diabetic Patients and Healthy Subjects, J. Clin. Endocrinol. Metab. 88 (2003) 220–224. 10.1210/jc.2002-021053.

[22] K.R. Hjøllund, C.F. Deacon, J.J. Holst, Dipeptidyl peptidase-4 inhibition increases portal concentrations of intact glucagon-like peptide-1 (GLP-1) to a greater extent than peripheral concentrations in anaesthetised pigs, Diabetologia 54 (2011) 2206–2208. 10.1007/s00125-011-2168-7.

[23] L. Juillerat-Jeanneret, Dipeptidyl Peptidase IV and Its Inhibitors: Therapeutics for Type 2 Diabetes and What Else?, J. Med. Chem. 57 (2014) 2197–2212. 10.1021/jm400658e.

[24] M. Hildebrandt, W. Reutter, J.D. Gitlin, Tissue-specific regulation of dipeptidyl peptidase IV expression during development, Biochem. J. 277 (1991) 331–334. 10.1042/bj2770331.

[25] W.J. Lu, Q. Yang, W. Sun, S.C. Woods, D. D’Alessio, P. Tso, Using the lymph fistula rat model to study the potentiation of GIP secretion by the ingestion of fat and glucose, Am. J. Physiol.-Gastrointest. Liver Physiol. 294 (2008) G1130–G1138. 10.1152/ajpgi.00400.2007.

[26] A.B. Kohan, S.M. Yoder, P. Tso, Using the lymphatics to study nutrient absorption and the secretion of gastrointestinal hormones, Physiol. Behav. 105 (2011) 82–88. 10.1016/j.physbeh.2011.04.056.

[27] L. Ohlsson, A.B. Kohan, P. Tso, B. Ahrén, GLP-1 released to the mesenteric lymph duct in mice: Effects of glucose and fat, Regul. Pept. 189 (2014) 40–45. 10.1016/j.regpep.2014.02.001.

[28] S.B. Reddiar, M. Abdallah, I.K. Styles, O.O. Müllertz, N.L. Trevaskis, Lymphatic uptake of the lipidated and non-lipidated GLP-1 agonists liraglutide and exenatide is similar in rats, Eur. J. Pharm. Biopharm. 200 (2024) 114339. 10.1016/j.ejpb.2024.114339.

[29] N. Dedousis, L. Teng, J.S. Kanshana, A.B. Kohan, A single-day mouse mesenteric lymph surgery in mice: an updated approach to study dietary lipid absorption, chylomicron secretion, and lymphocyte dynamics, J. Lipid Res. 63 (2022) 100284. 10.1016/j.jlr.2022.100284.

[30] N.L. Dedousis, L. Teng, A.B. Kohan, The Isolation of Flowing Mesenteric Lymph in Mice to Quantify In Vivo Kinetics of Dietary Lipid Absorption and Chylomicron Secretion, J. Vis. Exp. (2022). 10.3791/64338.

[31] N. Jejelava, S. Kaufman, J.-P. Krieger, M.M. Terra, W. Langhans, M. Arnold, Intestinal lymph as a readout of meal-induced GLP-1 release in an unrestrained rat model, Am. J. Physiol.-Regul., Integr. Comp. Physiol. 314 (2018) R724–R733. 10.1152/ajpregu.00120.2017.

[32] D.L. Coleman, The influence of genetic background on the expression of mutations at the diabetes (db) locus in the mouse VI: Hepatic malic enzyme activity is associated with diabetes severity, Metabolism 41 (1992) 1134–1136. 10.1016/0026-0495(92)90299-p.

[33] R.N. Kulkarni, K. Almind, H.J. Goren, J.N. Winnay, K. Ueki, T. Okada, C.R. Kahn, Impact of Genetic Background on Development of Hyperinsulinemia and Diabetes in Insulin Receptor/Insulin Receptor Substrate-1 Double Heterozygous Mice, Diabetes 52 (2003) 1528–1534. 10.2337/diabetes.52.6.1528.

[34] M. Haluzik, C. Colombo, O. Gavrilova, S. Chua, N. Wolf, M. Chen, B. Stannard, K.R. Dietz, D.L. Roith, M.L. Reitman, Genetic Background (C57BL/6J Versus FVB/N) Strongly Influences the Severity of Diabetes and Insulin Resistance in ob/ob Mice, Endocrinology 145 (2004) 3258–3264. 10.1210/en.2004-0219.

[35] E.D. Berglund, C.Y. Li, G. Poffenberger, J.E. Ayala, P.T. Fueger, S.E. Willis, M.M. Jewell, A.C. Powers, D.H. Wasserman, Glucose Metabolism In Vivo in Four Commonly Used Inbred Mouse Strains, Diabetes 57 (2008) 1790–1799. 10.2337/db07-1615.

[36] M.G. Tordoff, Taste Solution Preferences of C57BL/6J and 129X1/SvJ Mice: Influence of Age, Sex, and Diet, Chem. Senses 32 (2007) 655–671. 10.1093/chemse/bjm034.

[37] J. Qu, D. Wu, C.-W. Ko, Q. Zhu, M. Liu, P. Tso, Deficiency of apoA-IV in Female 129X1/SvJ Mice Leads to Diet-Induced Obesity, Insulin Resistance, and Decreased Energy Expenditure, Nutrients 15 (2023) 4655. 10.3390/nu15214655.

[38] L. Yang, X. Li, Y. Ji, A.B. Kohan, D.Q.-H. Wang, P.N. Howles, D.Y. Hui, J. Lai, P. Tso, Effect of ezetimibe on incretin secretion in response to the intestinal absorption of a mixed meal, Am. J. Physiol.-Gastrointest. Liver Physiol. 299 (2010) G1003–G1011. 10.1152/ajpgi.00294.2010.

[39] T. Vilsbøll, H. Agersø, T. Lauritsen, C.F. Deacon, K. Aaboe, S. Madsbad, T. Krarup, J.J. Holst, The elimination rates of intact GIP as well as its primary metabolite, GIP 3-42, are similar in type 2 diabetic patients and healthy subjects, Regul. Pept. 137 (2006) 168–172. 10.1016/j.regpep.2006.07.007.

[40] M. Toyozaki, M. Osaka, K. Kondo, M. Yoshida, High Fat and High Cholesterol Diet Induces DPP-IV Activity in Intestinal Lymph, J. Oleo Sci. 62 (2013) 201. 10.5650/jos.62.201.

[41] H. Nonaka, R. Ohue-Kitano, Y. Masujima, M. Igarashi, I. Kimura, Dietary Medium- Chain Triglyceride Decanoate Affects Glucose Homeostasis Through GPR84-Mediated GLP-1 Secretion in Mice, Front. Nutr. 9 (2022) 848450. 10.3389/fnut.2022.848450.

